# Preparatory antagonist muscle action scales with fall height in Guinea fowl

**DOI:** 10.64898/2026.12.23.776506

**Authors:** Brandon Reder, Daniel Bartlett, Sanjay Sivakumar, Andrew Biewener, Nicolai Konow

**Affiliations:** Department of Biological Sciences, University of Massachusetts Lowell. Lowell MA 01854; Concord Field Station, Harvard University. Bedford MA 01307

**Keywords:** coactivation, co-contraction, torque generation, fall-safety, anticipatory strategy

## Abstract

Impact forces during landing can be injurious, so bipeds often anticipate landing by plantarflexing and stiffening their ankle. However, the mechanisms underlying this preparatory strategy remain unclear. We elicited Guinea fowl (*Numida meleagris*) drop-landings from 2, 3, and 4 Center-of-Mass heights and measured muscle EMG, fascicle strains, and muscle forces during descent to determine how lateral gastrocnemius (LG) stiffens the ankle in-flight. We hypothesized that tibialis anterior (TA) contracts eccentrically against LG, resulting in antagonist force and torque overlap scaling with drop height. Both muscles activated within 80 ms of fall-onset, and recruitment intensity increased with drop height (GLM, *p* < 0.05). Peak ankle (123.4 ± 4.12°) and knee (98.1 ± 3.3°) extension at landing were comparable across heights (*p* > 0.05). During coactivation, LG fascicles shortened (-7.2 ± 0.9 % *L_O_*) onto their ascending force-length curve limb with the magnitude of shortening increasing with height (p < 0.05). By contrast, TA fascicles lengthened onto their descending limb (+5.4 ± 0.96% *L*_O_), with comparable TA fascicle strain magnitudes across heights (*p* > 0.05). Across all heights, positive LG fascicle work (1.4 ± 0.48 J/kg) coincided with negative TA fascicle work (−4.8 ± 1.8 J/kg), indicating net energy transfer from LG to TA, which increased antagonist torque overlap with drop height (*p* < 0.001). Our findings show that antagonist muscle action tunes ankle and leg stiffness before landing from falls to the anticipated impact intensity.

## 1. INTRODUCTION

Terrestrial animals must continually manage the force of gravity. According to Newton (Newton 1687), the impact force of a falling object depends on its mass and deceleration, which increases with fall height and the duration of impact that is governed by substrate properties and, for animals, leg stiffness. The peak ground reaction force can therefore be severe enough to cause musculoskeletal injury, a risk that grows with landing height and body size, given that body mass scales with volume, whereas bone and muscle strength scale with cross-sectional area (Haldane 1926, Biewener 1990, Biewener 1998). For legged animals that regularly encounter falls, jumps, and landings from height, the ability to detect, prepare for, and mitigate sudden impact forces is therefore crucial for avoiding injury.

Humans and other animals modulate leg stiffness (Ferris and Farley 1997) to land safely, yet the underlying musculoskeletal mechanism remains unclear. A stiffer limb limits joint flexion magnitude and velocity upon impact, protecting limb extensor muscles from rapid stretch, but at the cost of higher peak forces. Safe landing therefore requires leg stiffness to be matched to impact intensity. Leg stiffening may be managed via antagonist coactivation (simultaneous activation of an agonist/antagonist pair) of flexor–extensor muscle pairs (McNitt-Gray 1991, McNitt-Gray, Yokoi et al. 1994, Latash 2018). Antagonist coactivation prior to landing has been demonstrated across diverse species, including humans (Dyhre-Poulsen, Simonsen et al. 1991, McNitt-Gray 1991, Horita, Komi et al. 2002, Coventry, O’Connor et al. 2006, Niu, Wang et al. 2011, Niu, Wang et al. 2018, Hollville, Nordez et al. 2019), cats (Watt 1976, Prochazka, Schofield et al. 1977), and anurans (Noyes and Gillis 2009, Gillis, Akella et al. 2010, Gillis, Ekstrom et al. 2014, Schnyer, Gallardo et al. 2014, Cox and Gillis 2015, Ekstrom and Gillis 2015). In humans, the ankle is a key contributor to leg stiffness(Ferris and Farley 1997, Farley and Morgenroth 1999, Ferris, Aagaard et al. 2001), with a primary extensor, lateral gastrocnemius (LG) opposed by its primary flexor, tibialis anterior (TA). LG-TA coactivation underlying corresponding changes in leg stiffness has been shown in human landing and hopping studies (Ferris and Farley 1997, Horita, Komi et al. 2002, Arampatzis, Stafilidis et al. 2004, Hoffrén, Ishikawa et al. 2007, Hollville, Nordez et al. 2019, Jessup, Williams et al. 2025). However, coactivation patterns alone fail to reveal the contractile behavior of these muscles. Due to force-length (Gordon, Huxley et al. 1966) and force–velocity effects (Hill 1938), a muscle may be strongly recruited yet generate relatively little force and work. Consequently, preparatory control of ankle and leg stiffness prior to impact remains incompletely understood.

Because muscle activation intensity need not reflect mechanical output (Farina, Merletti et al. 2004, Martinez-Valdes, Negro et al. 2022), direct quantification of muscle force, strain, and velocity, is critical to our understanding of the mechanical role a muscle plays during in vivo behavior (Biewener and Baudinette 1995, Biewener 1998, Daley and Biewener 2003, Farina, Merletti et al. 2004, Martinez-Valdes, Negro et al. 2022). For instance, in turkey drop landings LG activates near-instantaneously at fall onset, increasing force in a ramp-like manner until impact (Konow and Roberts 2024). The galliform LG and TA connect via long, compliant tendons at the foot (Gatesy 1995, Buchanan and Marsh 2001, Matson, Konow et al. 2012). Elastic action of these tendons may significantly delay peak force and power transfer (Konow, Azizi et al. 2012, Roberts and Konow 2013, Konow and Roberts 2015). Series elastic compliance also facilitates divergent fascicles strain trajectories and velocity profiles as compared to the muscle-tendon unit (MTU)(Konow and Roberts 2015). Although LG-TA coactivation has been measured during human falls (Mrdakovic, Ilic et al. 2008, Webster, Pietrosimone et al. 2016, Sosa, Devora et al. 2020), the mechanical consequences of TA action during impact preparation remain uncharacterized. We therefore recorded activation, fascicle strain, and MTU force from TA and LG in guinea fowl (*Numida meleagris*) during drop landing descents from three heights to quantify antagonist action between TA and LG in terms of coactivation (overlap in EMG activity), co-contraction (antagonist fascicle strain), and antagonist force generation overlap, together with limb kinematics, and leg stiffness. We hypothesized that with increasing drop height, TA and LG recruitment intensity would increase, intensifying antagonist coactivation and co-contraction, with MTU force ramping up akin to the turkey LG (Konow & Roberts 2024) as leg stiffness increased. Second, we sought to characterize the mechanical function of TA and LG muscle fascicles, compared to their MTUs. We hypothesized that, as the limb was extended during free-fall, primarily due to ankle plantarflexion, the LG MTU and its fascicles would do positive work, whereas the TA MTU and its fascicles would do net-negative work to resist ankle plantarflexion; thus enabling free-fall time to dictate appropriate leg stiffness for impact absorption.

## 2. MATERIALS AND METHODS

### 2.1 Animals and housing

Specimens of Guinea fowl (*Numida meleagris*; *N* = 8; 4F/4M, mean body mass 1.9 ± 0.4 kg; Supplementary Table S1) were purchased from commercial breeders and maintained on ratite diet and water *ad lib* under a 12/12h light/dark cycle at the Concord Field Station, Harvard University. All animal handling, instrumentation, and experiments followed USDA regulations and Harvard FAS IACUC protocol 20-09_04.

### 2.2 Surgery and instrumentation

For instrument implantation, each bird was induced on isoflurane anesthesia (4%, 2L O_2_/min) via mask and then intubated and maintained in a deep anesthetic plane (1.0 – 3.5%, 1L O_2_/min). Under aseptic conditions, the muscle tendon units (MTU) of TA and lateral gastrocnemius (LG) were exposed, and EMG electrodes were implanted into the belly of both muscles to measure time-varying muscle activation (on-offset) and recruitment (amplitude, integrated area). Pairs of 2mm sonomicrometry crystals were surgically implanted along fascicle lines of the anterior belly of TA and the proximal LG (above the aponeurosis) to measure time varying fascicle strain and velocity. A leaf-spring strain gauge (Richards and Biewener 2007, Konow, Collias et al. 2020) was attached to the TA tendon, and a E-buckle strain gauge (Daley and Biewener 2003, Schwaner, Gordon et al. 2023) was attached on the LG segment of the gastrocnemius tendon to measure time varying MTU force. Procedures lasted approx. 2 hours, with flunixin meglumine (2.5mg/kg) administered perioperatively and after 24 hours of recovery, in preparation for the *in vivo* experiment.

### 2.3 In vivo landing experiments

We used a previously published protocol (Konow and Roberts 2015, Konow and Roberts 2024). Fabric exercise straps were fitted around each wing of the instrumented bird, and tied to a pulley to elevate the bird to the desired starting height; either 2, 3, or 4-fold standing CoM heights of the bird. Follwing a verbal cue, the bird was dropped onto a force plate while we recorded limb (ankle, knee, and hip) kinematics with two high speed video cameras (Photron Fastcam SA3 1024x512pix, 125 fps, 1/500 shutter speed (s). For each bird, a minimum of three trials were collected for each drop height (Supplementary Table S2).

### 2.4 In situ ergometry experiments

Following the *in vivo* experiments, the bird was re-anesthetized on isoflurane for *in situ* ergometry experiment on each isolated muscle-tendon unit using a previously published protocol (Konow & Roberts, 2015). The distal tendon of first TA, and subsequently LG was severed at its tarsometatarsal insertion and tied to a servomotor lever-arm (Aurora Scientific 310C) using non-compliant Kevlar string. A custom bipolar nerve cuff was fitted around the sciatic nerve of the instrumented leg and after stimulus optimization (4-8 V; 125pps, 0.2ms; Grass S48), a series of tetanic contractions were elicited to enable force buckle calibrations (LG: Konow et al., 2012; TA: Konow et al., 2020). To calculate *in vivo* forces in Newtons, we regressed the time-varying strain gauge output (V) against servomotor force (N) measured during fixed-end tetanic contractions. Regression coefficients consistently exceeded 3.0 newtons per volt for all birds (Supplementary Table S3). Second, the force-length relationship of the muscle was measured by maximally stimulating the fixed-end preparation of each muscle from increasing passive lengths to determine the muscles peak force (F_MAX_) and optimal length (L_O_) for the muscle and its fascicles.

At completion of *in situ* experiments, birds were euthanized (Sodium pentobarbital; 120 mg/kg; IV). Both muscles were excised, and fascicle length, resting pennation, and muscle mass were measured to calculate physiological cross-sectional area (PCSA, cm^2^) for each muscle (Powell, Roy et al. 1984). We then computed time-varying muscle stress (σ = N/cm^2^) and fascicle strain (ε = *L* - *L*_O_/*L*_O_) for each muscle during drop landing descents.

### 2.5 Kinematics measurements

Time-varying knee angle (degrees) from drop onset until touchdown was calculated using the law of cosines, based on the distance between the hip and ankle markers and the known lengths of the tibiotarsus and tarsometatarsus. Changes in TA MTU length (TA ΔMTU) were calculated as the internal ankle angle (radians) times the ankle moment arm. Changes in LG musculotendon unit length (LG ΔMTU) were calculated as the external ankle angle (radians) times the distal moment arm, minus the internal knee angle (radians) multiplied by the knee moment arm.

### 2.6 Data conditioning

Electromyographic (EMG) signals were processed using the Cascaded IIR Filter algorithm in IgorPro (Settings: LO=0.25/HI=0.050/ORD=9). We normalized recruitment to peak voluntary recruitment (MVC) recorded during the experiment for each bird, typically elicited during a 4CoM drop. Activation onset was identified when recruitment rose above two S.D. of the mean baseline activity (Roberts and Gabaldon 2008). We integrated percent recruitment measurements across free-fall duration to quantify integrated EMG (iEMG) for each muscle.

Time-varying individual muscle torque (N*m) was calculated by multiplying MTU force (N) by each muscle’s moment arm (determined to be constant across the joint excursions measured *in vivo* (Supplementary Fig. S3). Fascicle and MTU strains were expressed as normalized strain ((*L*-*L*_O_)/*L*_O_) (Konow and Roberts 2015). Tendon length change was calculated by dividing time-varying MTU forces measured *in vivo* with an estimate of tendon stiffness, the latter being the slope of the relationship between muscle force and sonomicrometry measurements of fascicle length recorded during fixed-end contractions *in situ* (Roberts, Marsh et al. 1997, Konow, Azizi et al. 2012, Konow and Roberts 2015, Janneke Schwaner, Mayfield et al. 2024). Tendon velocity was then calculated as the derivative of time-varying tendon length-change. Power (W) was computed as the product of fascicle, MTU, or tendon velocity (m*s^-1^) and force. Mass-specific power (W*kg^-1^) was computed for fascicle, MTU, and tendon as power over MTU mass. Work and energy (J) was quantified as the area under the time-varying power curve, and normalized to MTU mass (J*kg^-1^). Antagonist torque impulse (ATI) was calculated as the integral of overlapping TA and LG torque impulses, normalized by body mass (kg). Mean antagonist torque impulse was calculated by dividing ATI by fall duration (s), normalizing the quotient by animal mass. Following previous studies, leg stiffness (K_LEG_) was calculated as the peak force divided by the change in effective leg length (hip to ankle distance) (Alexander 1984) from touch down to peak ground reaction force(Ferris and Farley 1997, Konow and Roberts 2024).

### 2.7 Statistical analyses

Ankle and knee excursions were compared using general linear models (GLM), factoring ankle and knee extension as dependent variables, height as a fixed factor, and subject as a random factor. For the LG and TA muscles, the following response variables were analyzed using GLM with height as the fixed factor (Supplementary Table S4): iEMG, MTU strain, fascicle strain, MTU work, fascicle work, and tendon energy. LG fascicle strain did not fulfill assumptions for parametric analyses, so Kruskal–Wallis tests were used. When significant effects were detected, post-hoc, pairwise comparisons were performed using Tukey’s HSD or a two-sided Dunnet t-test when Tukey’s HSD found no significance. For pair-wise comparisons of power and work output from the MTU and fascicles of TA with respect to LG at each height we used paired t-tests. We used α = 0.05 as the significance criterion for all statistical tests. All analyses were conducted in SPSS v32 (IBM). Full results of statistical tests are found in Supplementary Table S4 and Table S5.

## 3. RESULTS

### 3.1. Antagonist coactivation of LG and TA

Activation of TA occurred 51.4 ± 6.1 ms whereas LG activation occurred 84.0 ± 8.0 ms after fall onset; neither differed across heights (both *p* > 0.0505; Fig. 2A). TA recruitment intensity increased with height (2CoM: 4.65 ± 0.57, 3CoM: 7.94 ± 1.07, 4CoM: 8.44 ± 0.88 %MVC; *p* = 0.006), with differences between 2CoM and both 3CoM (*p* = 0.005) and 4CoM (*p* = 0.006; Fig. 2B). LG recruitment intensity also varied with height (*p* = 0.007), differing between 2CoM and both 3CoM (*p* < 0.001) and 4CoM (*p* < 0.001; Fig. 2B).

**Fig. 1:**
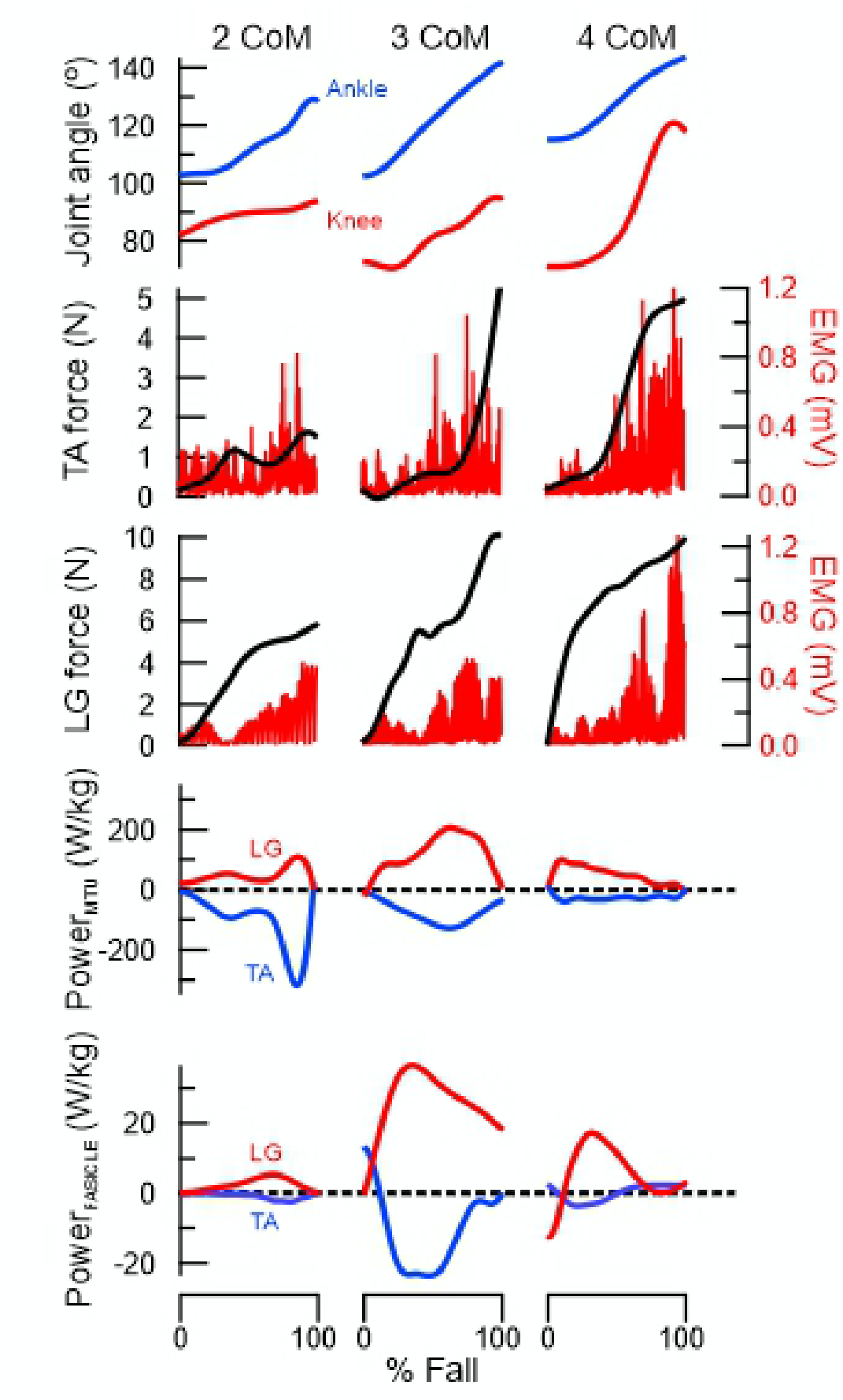
Representative *in vivo* measurements from falls initiated at 2 CoM, 3 CoM, and 4 CoM heights (relative to bird standing Center of Mass height). Both the ankle and knee extend (plantarflex) throughout drop (drop onset until toe down). TA and LG are activated briefly after fall onset, and initiate force development. LG fascicle and MTU (muscle-tendon-unit) produce positive work while TA fascicle and MTU produce negative work.

**Fig. 2:**
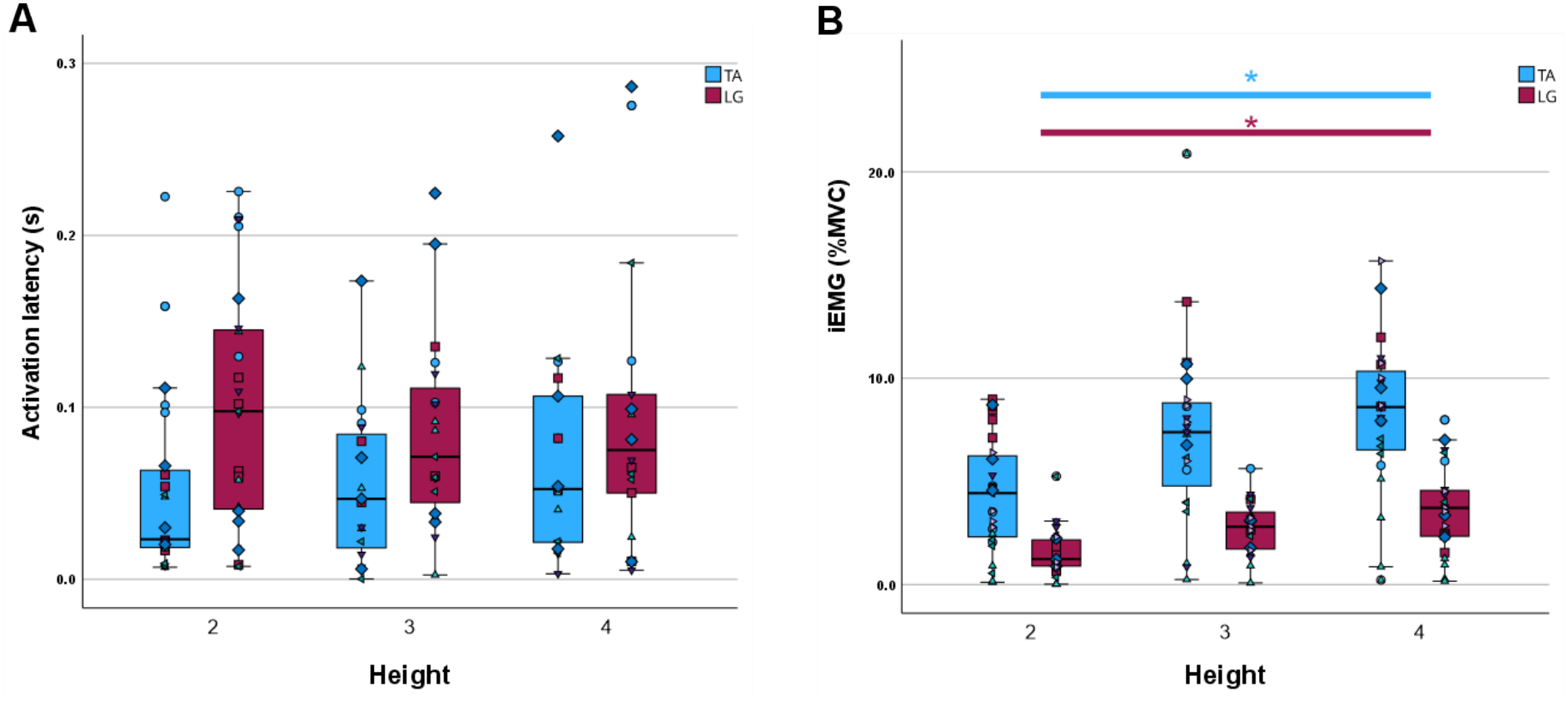
Electromyography data on latency between fall onset and muscle activation (s) from different heights (x-axis, relative to animal standing Center of Mass height). (A) TA and LG co-activate shortly (mostly < 0.1s) after fall onset. (B) Mean integrative EMG (iEMG) for TA and LG. EMG was rectified and scaled to percent of maximum voluntary contraction. Area underneath the scaled EMG curve was divided by activation duration during fall to produce mean. Mean iEMG increases with height (2-4 CoM) for both muscles.

### 3.2. Antagonist kinematics and strains

Ankle (123.4 ± 4.1°) and knee (98.1 ± 3.3°) angles upon impact were unaffected by height (*p* = 0.317 and 0.853, respectively; Fig. 3A). Ankle (27.3 ± 2.1°) and knee (35.1 ± 3.1°) extension amplitudes also did not vary with height, although significant individual effects were present (*p* = 0.019 and 0.017; Fig. 3B). The TA MTU lengthened by 5.5 ± 0.4% and the LG MTU shortened by 4.9 ± 0.6% of initial length during fall, with no height effects; significant individual effects were found for the LG MTU (*p* < 0.001; Fig. 3C). TA fascicles (*L*_O_ = 14.7 ± 1.2 mm) lengthened by 5.4 ± 1.0% *L*_O_ during descent, with strain at impact averaging 5.9 ± 1.8% *L*_O_, and no effect of height but significant individual effects for strain (*p* < 0.001; Figs. 3D, 4). LG fascicles (*L*_O_ = 14.6 ± 2.1 mm) shortened by 7.2 ± 0.9% *L*_O_ during descent independent of height, with greater negative strain at impact as height increased (2CoM: -4.0 ± 2.0%, 3CoM: -9.7 ± 1.5%, 4CoM: - 10.9 ± 1.4%; *p* = 0.043), and with differences between 2CoM and both 3CoM (*p* = 0.002) and 4CoM (*p* < 0.001), as well as significant individual effects (*p* = 0.004).

**Fig. 3:**
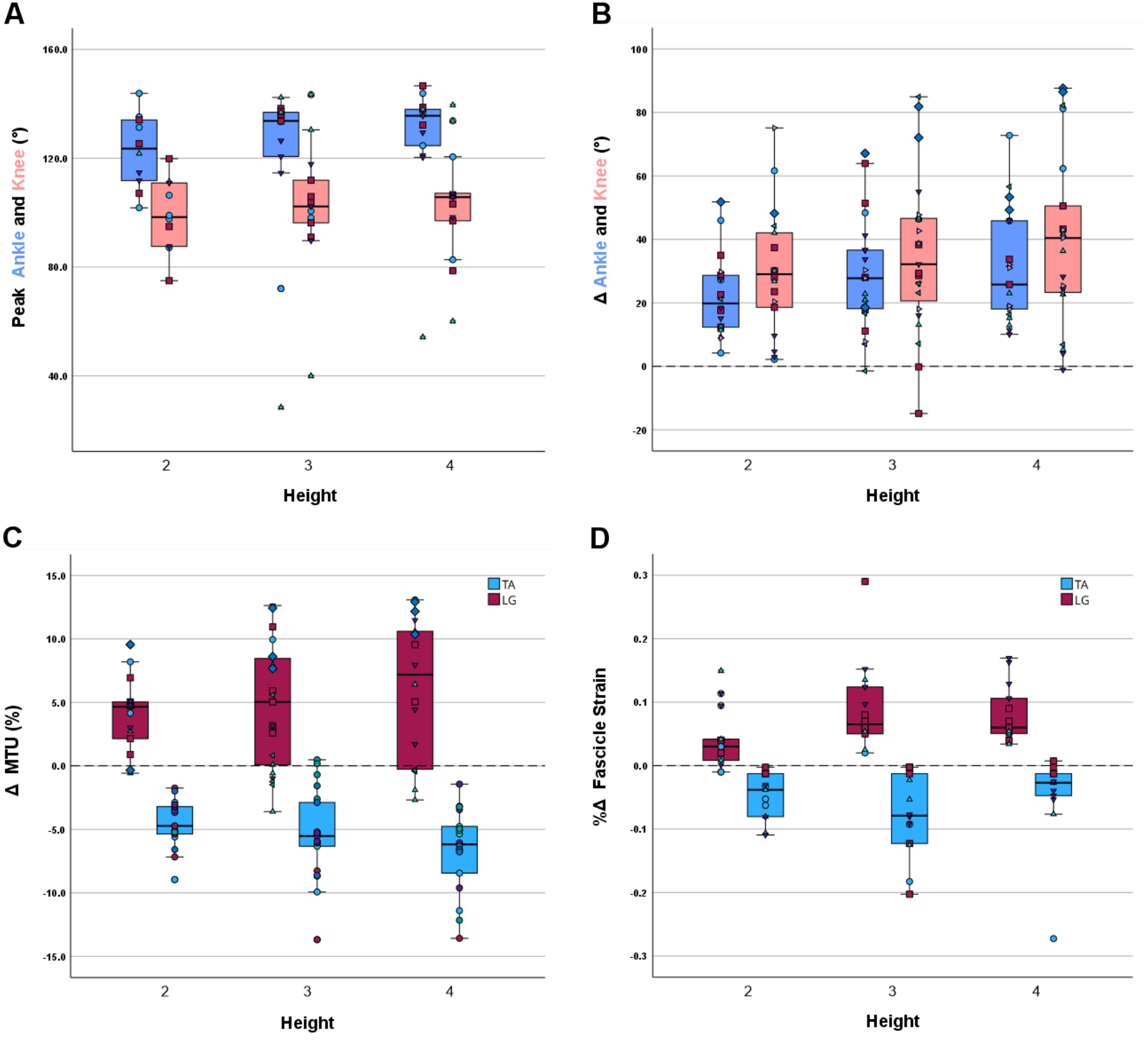
Joint kinematics and fascicle strain do not vary with height. (A) Peak ankle and knee extension does not significantly vary with height. (B) The magnitude of ankle and knee extension does not significantly vary with height. (C) LG MTU consistently shortens while TA MTU consistently lengthens. MTU strain for either muscle does not change with height. (D) LG fascicle consistently shortens while TA fascicle consistently lengthens. Fascicle strain for either muscle does not change with height.

**Fig. 4:**
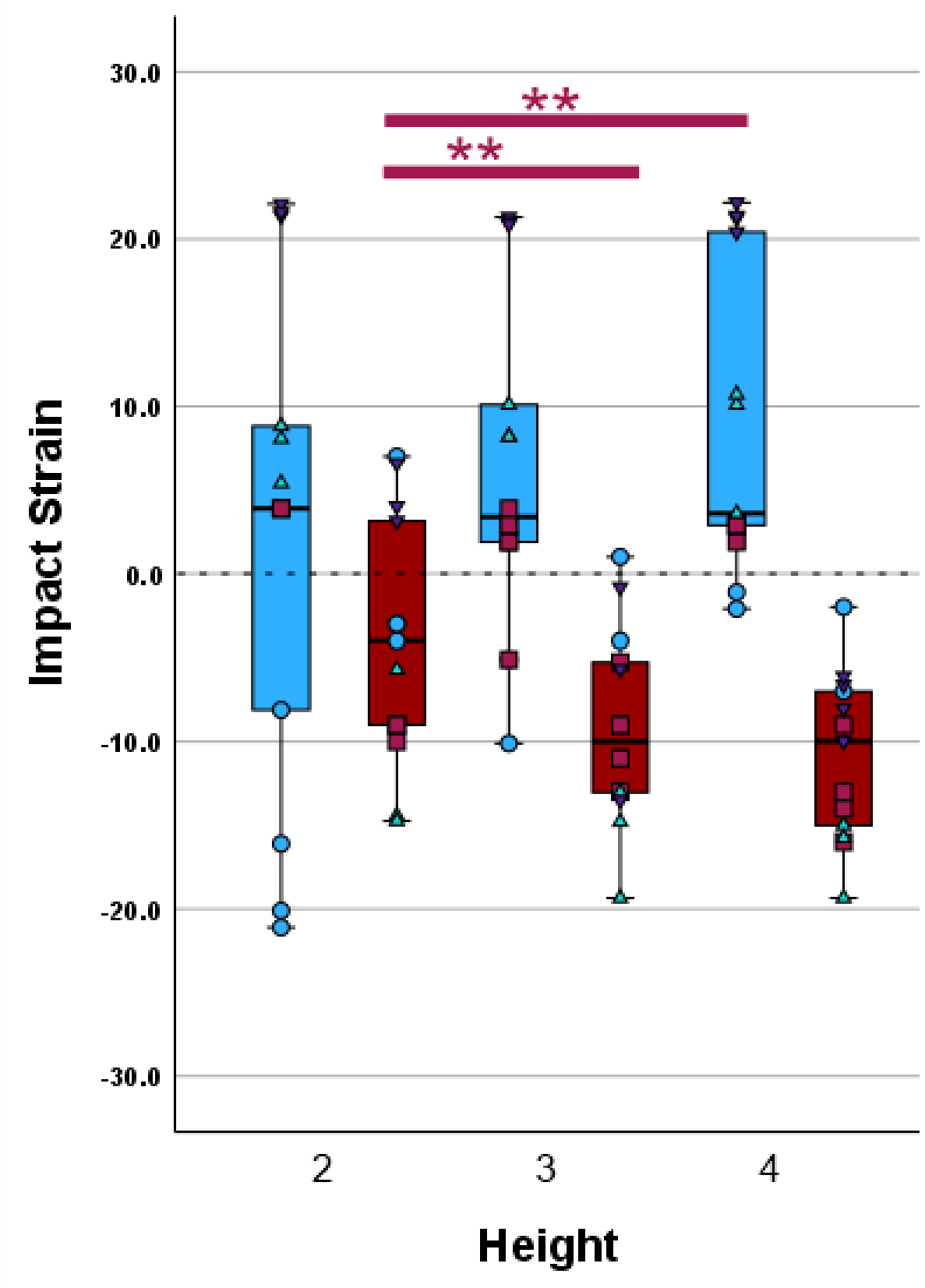
Fascicle strain (*L*-*L*_O_ / *L*_O_) percent upon impact. Optimal length (*L*_O_) is represented by the dashed zero line. TA fascicle strain exceeds *L*_O_ as TA operates on the descending force-length (FL) curve limb, with no significant difference between heights. LG fascicle strain falls below *L*_O_ as this muscle contracts progressively deeper onto the ascending FL limb as drop-height increases.

### 3.3. Antagonist forces

Peak isometric specific tension was 17.1 ± 1.3 kPa for TA and 19.4 ± 2.0 kPa for LG during free fall. Specific tension upon impact was unaffected by height for both muscles (TA: 6.67 ± 0.80 kPa, *p* = 0.163; LG: 2.49 ± 0.20 kPa, *p* = 2.09), although significant individual effects were present (*p* < 0.001; Supplementary Fig. S2). For TA, Tukey’s HSD showed a difference between 2CoM and 3CoM (*p* = 0.003). Force rise was also invariant across heights for both TA (105.9 ± 10.2 N·s⁻¹, *p* = 0.447) and LG (107.7 ± 16.3 N·s⁻¹, *p* = 0.709), with significant individual effects for TA (*p* < 0.001; Fig. 5A). By contrast, normalized antagonist torque impulse increased with height (*p* < 0.001), with differences between 2CoM and both 3CoM (*p* = 0.003) and 4CoM (*p* < 0.001), and significant individual effects (*p* < 0.001; Fig. 5B). Leg stiffness also increased with height (*p* < 0.001), differing between 2CoM and both 3CoM and 4CoM (*p* < 0.001; Fig. 5D).

**Fig. 5:**
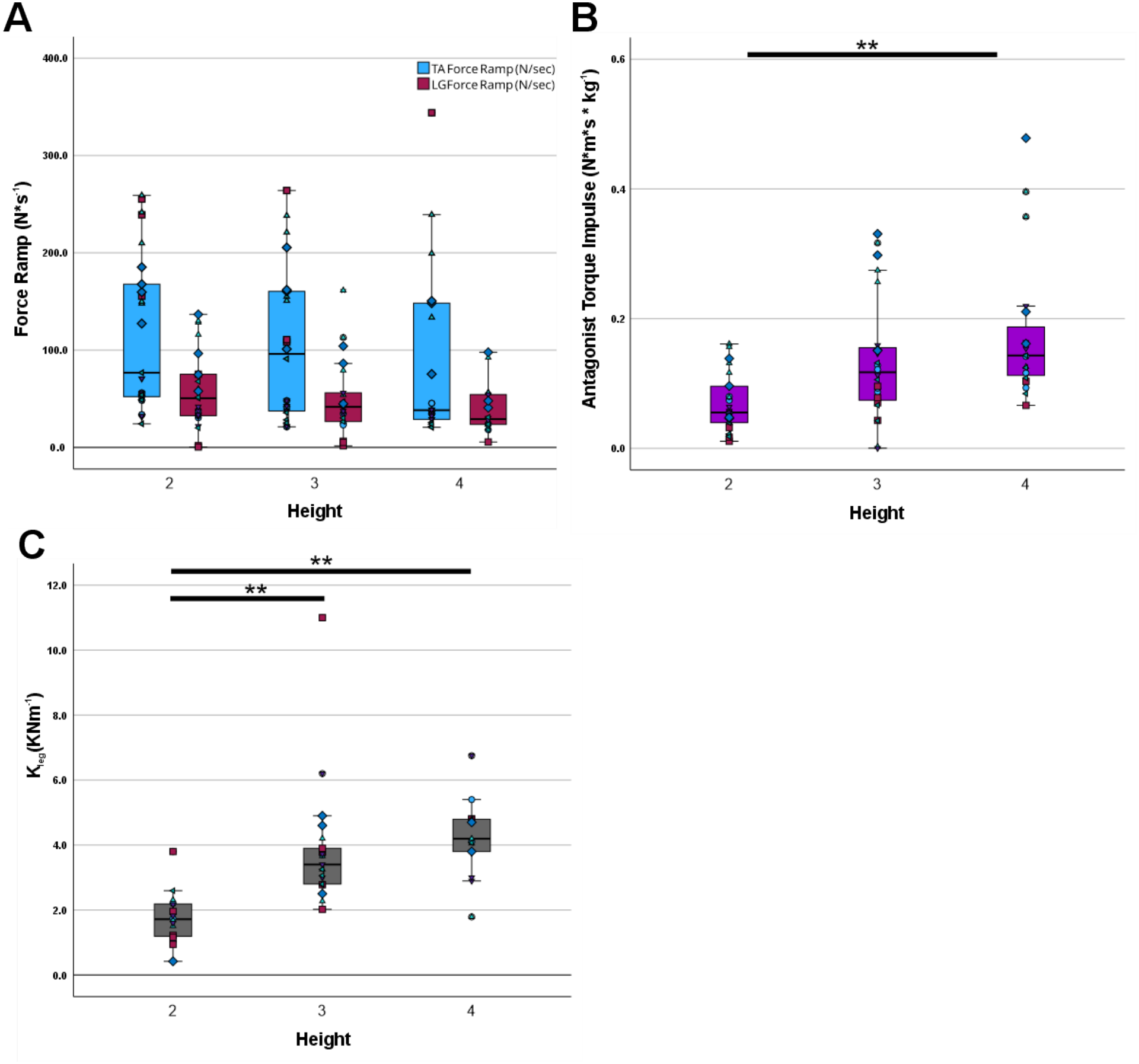
The duration of LG-TA antagonist action modulates Leg stiffness. (A) Force ramp-up (N*s^-1^) was invariant across drop heights for both muscles. (B) Antagonist torque impulse (N*s / kg) differed significantly between the lowest and greatest heights. (C.C) Leg stiffness increased significantly with drop height.

### 3.4. Antagonist power and work

Height had no significant effect on MTU power, fascicle power, MTU work, fascicle work, or tendon energy for either muscle (all *p* > 0.05; Fig. 6). Significant individual effects were observed for LG MTU and fascicle power (*p* = 0.013), LG MTU work (*p* = 0.009), and TA tendon energy absorption (*p* < 0.001). Significant differences in peak power and work between TA and LG were observed for both MTU and fascicle measures at all heights (p < 0.05; Fig. 6), apart from peak MTU power at 4 CoM, which did not reach significance (p = 0.057; Fig. 6).

**Fig 6:**
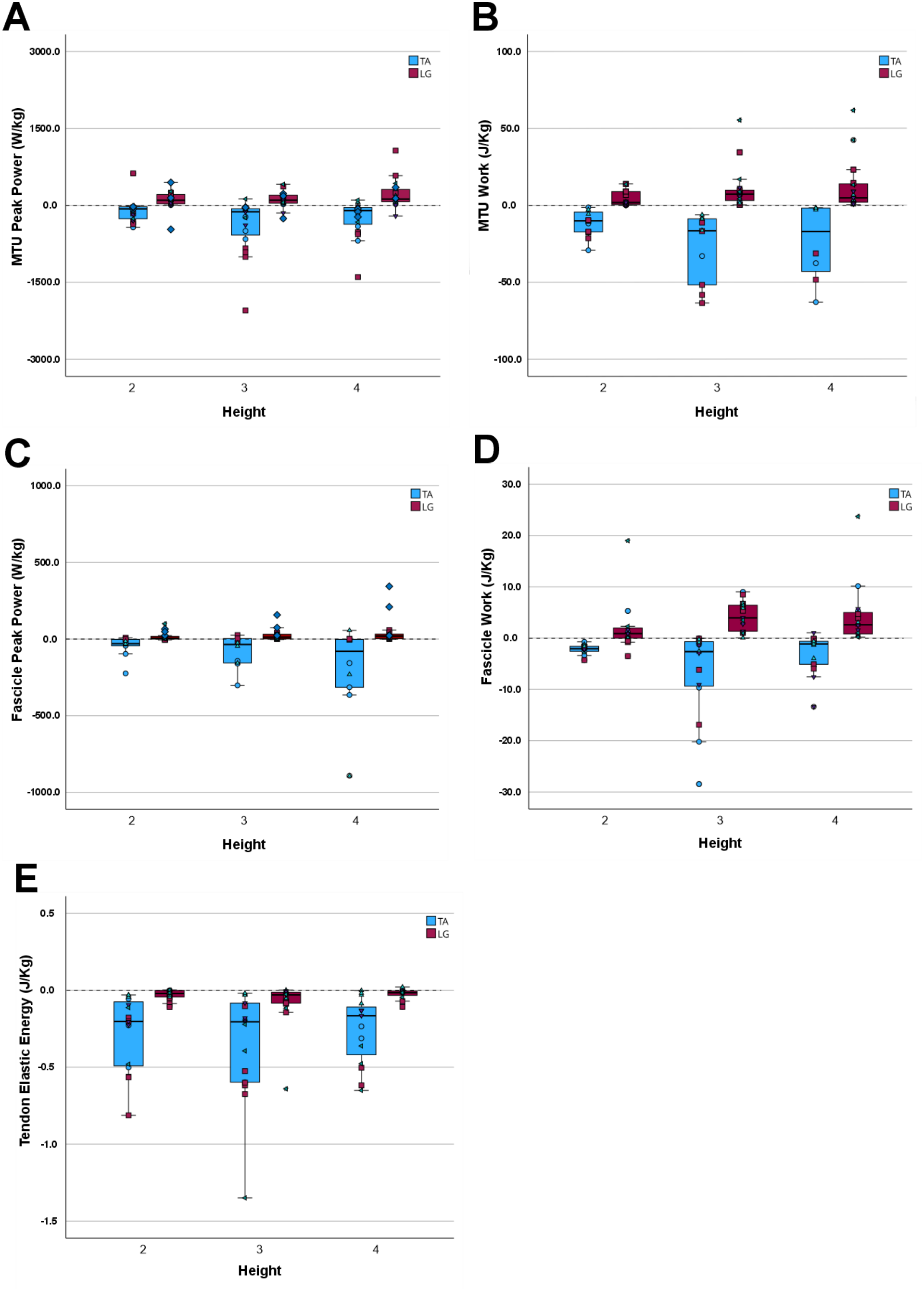
Mechanical behavior of TA and LG differed from one another at the whole MTU and fascicle scales. (A) The MTU of LG generated positive power whereas the TA MTU absorbed power. MTU power magnitudes did not vary significantly with height. (B) The fascicles of LG generated power whereas the TA fascicles absorbed power. The amounts of power produced and absorbed by the LG and TA fascicles respectively did not vary significantly with height. (C) The MTU of LG produced positive mechanical work whereas the TA MTU absorbed energy. The magnitude of work does not vary with height. (D) The LG fascicles generated positive work whereas the TA fascicles dissipated energy via active lengthening. (E) Force generation stretched the tendons of both muscles resulting in more elastic energy storage in tendon.

## 4. DISCUSSION

We hypothesized that antagonist action, specifically between the ankle dorsiflexor (TA) and the ankle plantarflexors, here represented by LG, would facilitate the graded force ramp-up previously reported for the turkey LG during free-fall (Konow & Roberts, 2024). Specifically, we predicted that TA activation would occur near-instantaneously with LG, with both recruitment intensity and force development increasing concomitantly and scaling with drop height for both muscles. This would explain the graded increase in leg stiffness upon impact with respect to free-fall height. These expectations were generally upheld by our data, with a few exceptions, as discussed below.

### 4.1. Antagonist coactivation

A rich literature exists on antagonist muscle coactivation, specifically concerning the near-synchronous timing of activity onset in the gastrocnemii (LG and MG) and the chief ankle dorsiflexor, TA in both avians and humans(Goodwin, Bing-He et al. 1997, Kellis 1998, Remaud, Cornu et al. 2009, Di Nardo, Mengarelli et al. 2015, Latash 2018, Billot, Duclay et al. 2022, Jorissen and van Wassenbergh 2026). Corresponding results exist for anurans that land on their forelimbs(Gillis, Akella et al. 2010, Gillis, Ekstrom et al. 2014, Schnyer, Gallardo et al. 2014, Cox and Gillis 2015, Ekstrom and Gillis 2015). Without the availability of single muscle force and torque measurements, prior studies concluded that antagonist coactivation results in the generation of force and torque with temporal overlap to control joint and leg stiffness (Dyhre-Poulsen, Simonsen et al. 1991, Arampatzis, Schade et al. 2001, Horita, Komi et al. 2002, Hoffrén, Ishikawa et al. 2007, Peng 2011, Kosaka, Sasajima et al. 2023). In line with those speculations, we observed rapid antagonist co-activation of TA, starting 51.4 ± 6.1 ms after drop onset (Fig. 2 A).

This result was mirrored in our LG data (84.0 ± 7.99 ms) and consistent with data from the turkey LG (Konow & Roberts 2024). The rate at which muscle recruitment intensity increased (Fig. 2A) was relatively constant for both muscles across drop heights, resulting in peak recruitment (Fig. 2B) scaling with fall duration, so that extended fall time facilitated appropriately graded muscle recruitment intensity upon impact.

### 4.2. Antagonist co-contraction

The fascicles of TA operated at 5.94 ± 1.84% above *L*₀ on average (Fig. 4), placing their operating range on the descending limb of the FL curve. By contrast, the fascicles of LG operated below *L_O_* (2CoM: -4.0 ± 2.0 *L_O_*%, 3CoM: -9.7 ± 1.5 *L_O_*%, 4CoM: -10.9 ± 1.39 *L_O_*%) shortening down the ascending limb before impact. Our LG findings agree with turkey LG (Konow and Roberts 2015) and fall in line with frog forelimb extensors (Azizi 2014) which also operate along the ascending limb inflight. The observed pattern of co-contraction indicates distinct strategies of pre-impact operation for this antagonist pair, consistent with the idea that stretch of the muscle fascicles after touchdown is inevitable for plantarflexor (LG) and unlikely for the dorsiflexor (TA) (Azizi, 2014).

### 4.3. Antagonist force and torque control

We expected force output from both muscles to scale with height, yet the rate of force increase during free-fall was relatively constant for both muscles across drop heights (Fig. 5A), mirroring findings from the turkey LG (Konow and Roberts 2024). However, antagonist torque *impulse* scaled with drop height (Fig. 5B) paralleling increases in leg stiffness (Fig 5C). This finding supports the hypothesis that antagonist co-contraction is a mechanism mediated by a clock-like increase in muscle recruitment, yielding increased antagonist torque impulse that increases leg stiffness in anticipation of greater GRF. Such modulation of leg stiffness is beneficial for limb stability as it reduces or prevents excessive joint movement (Ferris and Farley 1997, Ferris, Louie et al. 1998, Müller, Grimmer et al. 2010). Therefore, similar tuning of antagonist torque impulse may be present in other locomotor tasks that result in larger impact loads or necessitate greater stability requirements such as locomotion over uneven terrain or stair negotiation.

Peak MTU stress did not increase universally with drop height (Supplementary Fig. S2) as in turkey drop landings (Konow and Roberts 2015, Konow and Roberts 2024). Body mass the turkey studies averaged 4.7 ± 2.1 kg whereas our guinea fowl weighed 1.9 ± 0.4 kg (Supplementary Table S1). Differences in size scaling cause animals falling from equivalent heights to experience different ground reaction forces and resulting musculoskeletal stresses, which may approach or exceed the inherent safety factors of their musculoskeletal system (Haldane 1926, Biewener 1993). Future studies of guinea fowl could explore increasing drop-heights, beyond 4 CoM, which may elicit muscle stress responses like those of turkeys.

### 4.4. Leg extension kinematics during free-fall

The guinea fowl ankle and knee extended during most trials (Fig. 3A-B). Consequently, as TA MTU lengths tracked ankle kinematics, ankle extension resulting in TA MTU lengthening, whereas the LG MTU shortened (Fig. 3C). Fascicle strain behaviors mirrored MTU strain dynamics, likely due to the low MTU forces (13.34 ± 1.75 N) which were unlikely to yield much series elastic (aponeurosis and tendon) stretch. Consequently, TA fascicles lengthened, whereas LG fascicles shortened (Fig. 3D). Neither peak nor mean ankle and knee extension varied significantly across heights, indicating that the birds maintained limb joint operation within a confined range-of-motion regardless of impact conditions. Extended limb posture likely serves to preempt excessive limb collapse upon ground contact (Konow & Roberts 2024). As limb collapse, decrease in internal ankle angle stretches the plantarflexors, so commencing free-fall with a relatively extended limb may reduce risks of muscles operating at excessively long lengths, which may increase injury susceptibility. However, neither joint approached full extension (∼180°), suggesting that birds adopt a specific pre-impact posture to optimize TA and LG fascicle operating lengths on their respective force-length curves (Section 4.2).

### 4.5. Muscle work and energy shuttling across the ankle during free-fall

Based on leg kinematics, we anticipated opposing mechanical functions TA and LG during freefall. We found that mass-specific power and work by LG, for both the MTU and its fascicles were positive (Fig. 6A-B). The positive work likely plantarflexed the foot during descent. Conversely, the TA MTU and its fascicles produced negative work (Fig. 6 A-B) and absorbed energy (Fig. 6C-D). Energy absorbed by TA was nearly double the energy produced by LG (MTU: TA: -20.4 ± 3.7 J/kg vs LG: 8.3 ± 1.3 J/kg; fascicle: TA: -4.8 ± 1.8 J/kg TA vs LG: 1.4 ± 0.48 J/kg). The differences in energy between muscles is not readily explained by muscle size as LG is both larger and has a greater PCSA than TA (Supplementary Table S1). However, it may be explained by TA functioning as antagonist to both LG and the other plantarflexors.

The contrasting patterns of net work, positive for LG and negative for TA, indicate net transfer of energy from the plantarflexors to TA for dissipation during free-fall. This pattern of energy flow may explain some of the “missing work” in calculations for distal limb extensors in the turkey by Konow and Roberts (2015). This discovery also demonstrates a pattern of energy transfer across a given limb joint, as opposed to the oft studied energy transfer proximodistally in the limb, across several joints (Prilutsky and Zatsiorsky 1994, Prilutsky, Herzog et al. 1996, Prilutsky, Petrova et al. 1996). Peak tendon elastic energy was an order of magnitude lower than MTU work both muscles (tendon: ∼1.5 J/kg; MTU: ∼55 J/kg; Fig. 6B&E), and comparable to LG tendon energy reported previously for walking guinea fowl (Daley and Biewener 2003). We speculate that energy transfer between antagonists across a given joint likely occurs during periods of antagonist coactivation during other modes of unsteady locomotion, and in response to gait perturbations (Theodorakis, Bohm et al. 2025, Stokanović, Mohseni et al. 2026). The absence of significant difference in net work generated by both muscles across heights indicates a relatively constant work requirement for limb and ankle extension. Additional muscle force produced during longer falls does not increase joint work but instead contributes to increased joint and leg stiffening (Fig 5C).

### 4.6. Study limitations

Limitations of our study included considerable variability in bird behavior during free-falls. Although most trials involved a single, relatively smooth phase of leg extension prior to landing, some birds briefly flexed their limbs before extending them, whereas others exhibited multiple cycles of leg flexion and extension during falls. These atypical behaviors were excluded from analyses to improve data consistency across trials. Future analyses could focus on fascicle force and work fluctuations with respect to leg kinematics variability and energy absorption upon landing. Ankle actuator behavior may also differ if the wings were unrestricted. Consequently, the neuromuscular strategies observed here may not fully capture the range of responses available during natural landings. Additionally, the birds were not blindfolded and retained full visual, as well as auditory, and proprioceptive input in the experiment. As the birds were trained with an auditory cue immediately before release, they likely anticipated the drop, potentially reducing reliance on reflexive responses mediated by their vestibulocochlear system and lumbosacral organ (Necker 2006, Nilgun and Ismail 2021). This is relevant because reflex latencies of distal limb muscles in guinea fowl are brief, approximately 30-40 ms (Daley, Voloshina et al. 2009). Another source of variability arose from asymmetrical landings. Some birds contacted the ground with one foot before the other. This may have influenced muscle recruitment patterns, as TA and LG activation differs between dominant and non-dominant limbs during human drop landings (Niu, Wang et al. 2011) Consequently, behavioral and landing variability may have contributed to the observed variation in neuromuscular responses.

Usable data availability varied across subjects due to the complexity of the instrumentation, with three devices implanted across two muscles in each animal. Consequently, the effective sample size differed among response variables according to their data requirements. Antagonist torque impulse depended on functional strain gauge recordings from both muscles, whereas fascicle power and work required simultaneous strain gauge and sonomicrometry measurements within a muscle. Because these variables relied on multiple instruments operating successfully at the same time, they had the lowest number of observations.

### 4.7. Conclusions

Overall, our findings from guinea fowl drop-landing descents show that muscles acting as antagonists across the ankle are electromyographically active, undergo opposing contractions, generating force near-immediately following drop initiation and well before toe-down. Moreover, our concurrent measurements of fascicle strains and MTU forces from TA and LG provide the first direct evidence for transfer of mechanical energy across the ankle joint during free fall. These preparatory actions facilitate matching of leg stiffness to impact intensity, through a simple graded ramp-up in antagonist muscle recruitment and torque generation at the ankle. Our results indicate that antagonist ankle muscle action serves to stabilize the ankle joint prior to impact and highlight antagonist co-contraction as a potential strategy for reducing the risks of injury during ground impact in landings from a drop or a fall.

## 5. Ethics Statement

Animal care and use was approved by the Harvard University and University of Massachusetts Lowell IACUC in compliance with state and federal law.

## 6. CRediT authorship contribution statement

**BR:** Study lead, data curation, formal analysis, data visualization, validation, resources, writing – original draft, writing – review & editing,

**DB:** Investigation, validation, writing – review & editing.

**SS:** Investigation, formal analysis, data curation.

**AAB:** Conceptualization, funding acquisition, writing – review & editing.

**NK:** Conceptualization, funding acquisition, project administration, supervision, methodology, resources, investigation, Validation, Writing – review & editing.

## 8. Acknowledgements

Members of the Konow and Biewener lab groups, in particular Colin Goodman, Remy Delplanche, and Robert Brocklehurst assisted with experiments and commented on an early draft of this manuscript. Pedro Ramirez provided invaluable assistance with animal husbandry and care. We appreciate the infrastructure support from Harvard University’s Concord Field Station which enabled us to conduct this work.

## Supplementary materials

**Supplementary Fig. S1:**
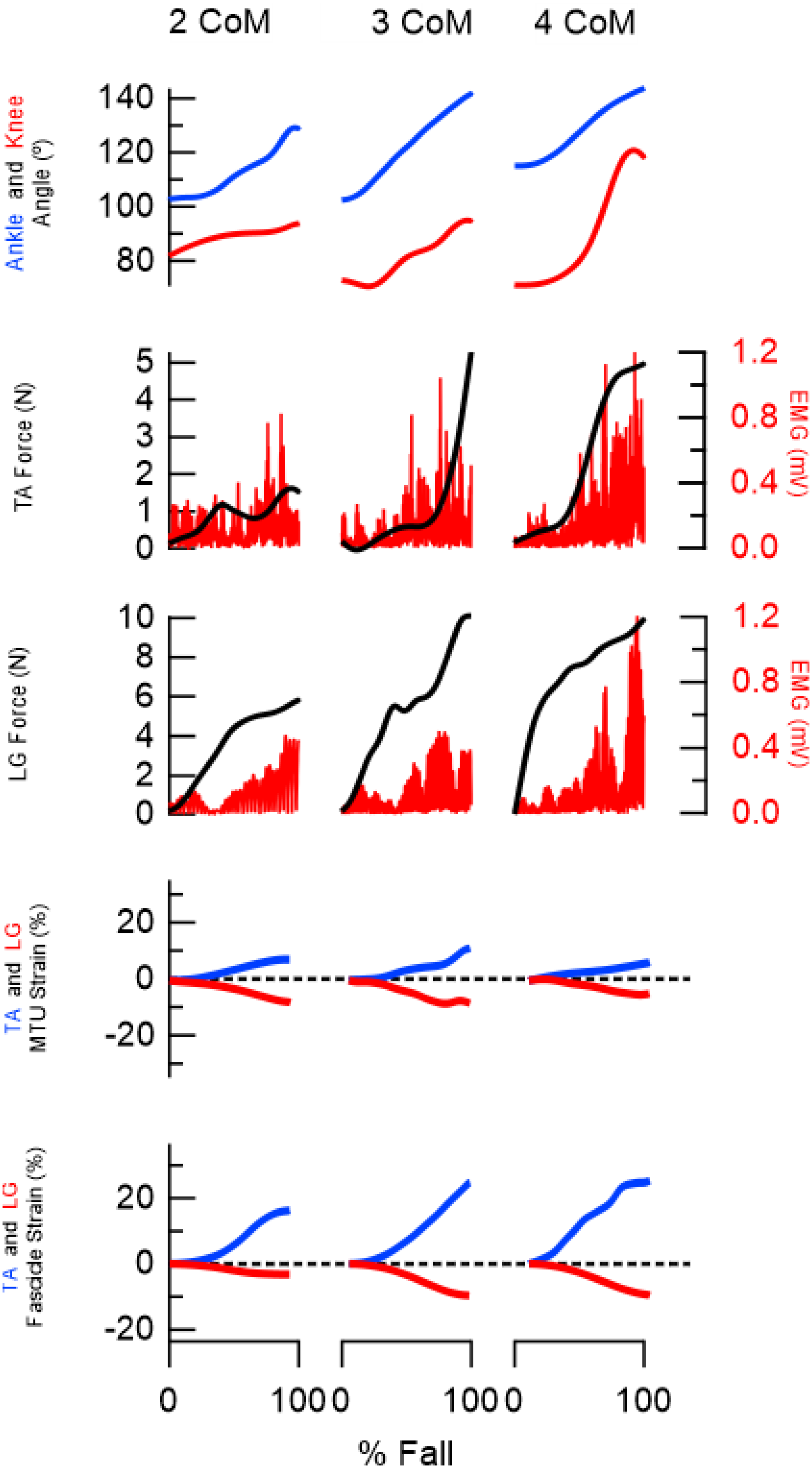
Fundamental measurements from instruments and kinematics. TA MTU and fascicle lengthen during drop while LG MTU and fascicle shorten during drop.

**Supplementary Fig. S2:**
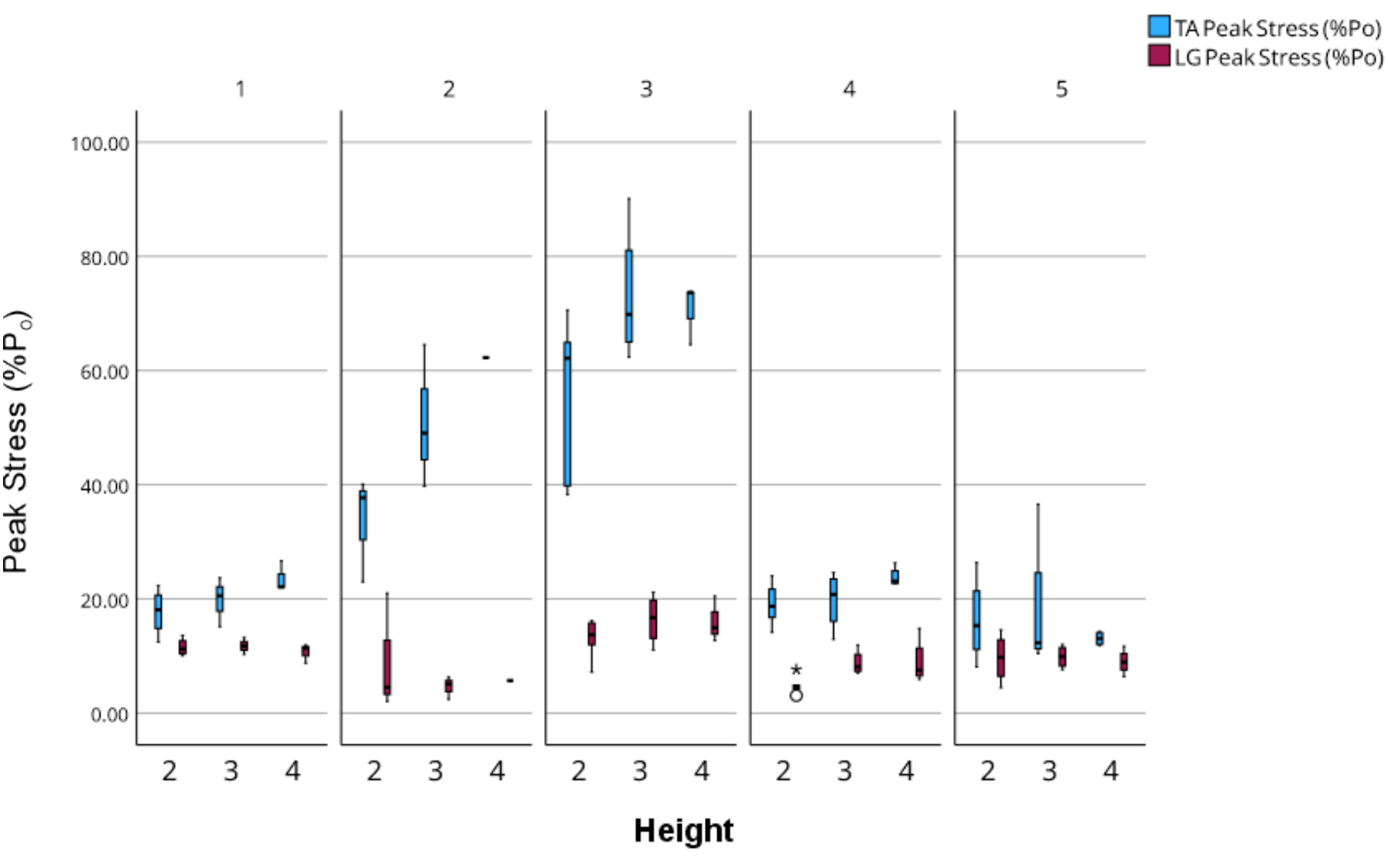
Variability of peak muscle stresses across preparations.

**Supplementary Fig. S3:**
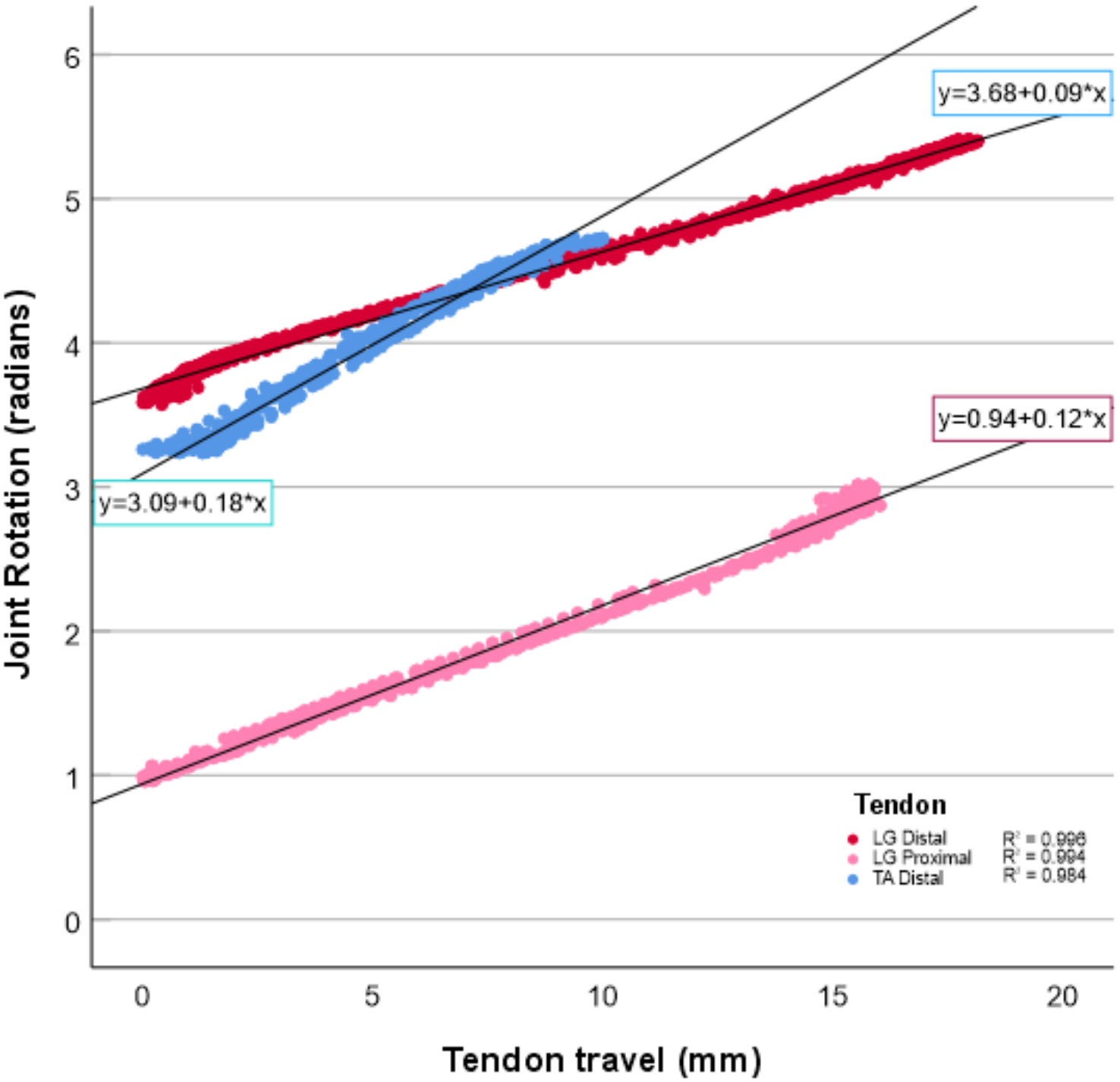
Moment arm values derived from tendon travel experiments. Moment arms (slope) are highly monotonic with high R^2^ values (> 0.9).

**Supplementary Table S1:** Metadata for subjects included in this study.

| *Bird ID* | *Body Mass (kg)* | *TA Mass (g)* | *LG Mass (g)* | *TA PCSA* | *LG PCSA* | *Sex\** |
|---|---|---|---|---|---|---|
| *1* | 1.4 | 4.9 | 8.3 | 3.2 | 6.1 | Female |
| *2* | 1.5 | 5.9 | 10.0 | 4.0 | 6.3 | Female |
| *3* | 1.9 | 6.1 | 9.0 | 4.3 | 4.6 | Female |
| *4* | 1.4 | 4.7 | 8.1 | 4.5 | 4.5 | Male |
| *5* | 1.6 | 6.2 | 10.4 | 5.1 | 6.8 | Male |
| *6* | 2.2 | 5.6 | 9.8 | 6.9 | 5.9 | Male |
| *7* | 2.6 | 8.4 | 13.5 | 5.2 | 7.6 | Male |
| *8* | 2.3 | 8.4 | 11.4 | 5.1 | 6.9 | Female |
| *Mean* | 1.9 | 6.3 | 10.1 | 4.8 | 6.1 |  |
| *S.D.* | 4.4 | 1.3 | 1.6 | 1.0 | 1.0 |  |
| *S.E.M.* | 1.6 | 0.5 | 0.6 | 0.4 | 0.4 |  |

\*Sex was determined post-mortem and not selected pre-experiment.

**Supplementary Table S2:** Number of usable trials for EMG, sonomicrometry (Sono), and force measurements of (TA) and LG at each height condition (2-4). Values represent the number of usable trials per bird. Dashes (—) indicate conditions for which measurements were not obtained. Sono recordings generally yielded fewer usable trials than EMG and force measurements.

|  | EMG |  |  |  |  |  | Sono |  |  |  |  |  | Force |  |  |  |  |  |
|  | TA |  |  | LG |  |  | TA |  |  | LG |  |  | TA |  |  | LG |  |  |
| Bird ID | **2** | **3** | **4** | **2** | **3** | **4** | **2** | **3** | **4** | **2** | **3** | **4** | **2** | **3** | **4** | **2** | **3** | **4** |
|---|---|---|---|---|---|---|---|---|---|---|---|---|---|---|---|---|---|---|
| 1 | — | — | — | — | — | — | — | — | — | — | — | — | 6 | 3 | 2 | 6 | 3 | 2 |
| 2 | 2 | 3 | 3 | 2 | 3 | 3 | — | — | — | — | — | — | 3 | 3 | 3 | 3 | 3 | 3 |
| 3 | 5 | 2 | 3 | 5 | 2 | 3 | 4 | 2 | 2 | 4 | 2 | 2 | 5 | 4 | 3 | 5 | 4 | 3 |
| 4 | 4 | 4 | 4 | 4 | 4 | 4 | — | — | — | — | — | — | 5 | 4 | 4 | 5 | 4 | 4 |
| 5 | 4 | 4 | 3 | 4 | 4 | 3 | 4 | 4 | 3 | 4 | 4 | 3 | 4 | 4 | 4 | 4 | 4 | 4 |
| 6 | 4 | 4 | 3 | 4 | 4 | 4 | — | — | — | — | — | — | 4 | 4 | 3 | 4 | 4 | 3 |
| 7 | 3 | 3 | 3 | 3 | 3 | 3 | 3 | 3 | 3 | 3 | 3 | 3 | 3 | 3 | 3 | 3 | 3 | 3 |
| 8 | 4 | 4 | 4 | 4 | 4 | 4 | 4 | 4 | 3 | 4 | 4 | 3 | — | — | — | 4 | 4 | 3 |

**Supplementary Table S3:** Force transducer calibrations (Newtons per Volts).

|  | *LG* |  | *TA* |  |
| *Bird* | N/V | r<sup>2</sup> | N/V | r<sup>2</sup> |
|---|---|---|---|---|
| *1* | 39.8 | 0.99 | 28.5 | 0.94 |
| *2* | 33.0 | 0.99 | 24.4 | 0.96 |
| *3* | 12.0 | 0.99 | 9.8 | 0.99 |
| *4* | 8.1 | 0.99 | 211.0 | 0.99 |
| *5* | 24.8 | 0.78 | 13.0 | 0.84 |
| *6* | 11.1 | 0.99 | 11.8 | 0.99 |
| *7* | 22.9 | 0.99 | 3.3 | 0.96 |
| *8* | 22.4 | 0.99 | - | - |

**Supplementary Table S4.** Summary of statistical tests

| **Domain** | **Response variable** | **Test** | **Test statistic** | **df** | **P** | **Post-hoc result** | **Subject effect** |
|---|---|---|---|---|---|---|---|
| Activation | TA onset | GLM | F = 0.981 | 2, 6.051 | 0.762 | None | — |
| Activation | LG onset | GLM | F = 0.256 | 2, 12.824 | 0.778 | None | — |
| Activation | TA recruitment | GLM | F = 8.477 | 2, 10.667 | **0.006** | 2 vs 3; 2 vs 4 | — |
| Activation | LG recruitment | GLM | F = 8.291 | 2, 10.235 | **0.007** | 2 vs 3; 2 vs 4 | — |
| Kinematics | Ankle angle at impact | GLM | F = 1.318 | 2, 8.568 | 0.317 | None | — |
| Kinematics | Knee angle at impact | GLM | F = 0.160 | 2, 24.3 | 0.853 | None | — |
| Kinematics | Ankle extension | GLM | F = 1.645 | 2, 15.603 | 0.225 | None | p = 0.019 |
| Kinematics | Knee extension | GLM | F = 1.236 | 2, 16.691 | 0.317 | None | p = 0.017 |
| Strain | TA MTU strain | GLM | F = 2.638 | 2, 11.9 | 0.113 | None | — |
| Strain | LG MTU strain | GLM | F = 2.408408 | 2, 8.4141 | 0.149149 | None | — |
| Strain | TA fascicle strain | GLM | F = 1.521 | 2, 6.48 | 0.287 | None | p < 0.001 |
| Strain | LG fascicle strain | GLM / reported Kruskal–Wallis | F = 5.442 | 2, 6.241 | **0.043** | 2 vs 3; 2 vs 4 | p = 0.004 |
| Force | TA force at impact | GLM | F = 6.400 | 2, 10.981 | **0.014** | 2 vs 3 | p < 0.001 |
| Force | LG force at impact | GLM | F = 16.754 | 2, 12.949 | 0.094 | None | p < 0.001 |
| Force | TA force-rise rate | GLM | F = 0.869 | 2, 10.691 | 0.447 | None | p < 0.001 |
| Force | LG force-rise rate | GLM | F = 0.370 | 2, 4.833 | 0.709 | None | P = 0.02 |
| Torque | Antagonist torque impulse | GLM | F = 19.642 | 2, 10.482 | **<0.001** | 2 vs 3; 2 vs 4 | p < 0.001 |
| Torque | Mean antagonist torque | GLM | F = 9.875 | 2, 8.91 | **0.006** | Dunnett: 2 vs 4; Tukey: none | p < 0.001 |
| Mechanics | Leg stiffness | GLM | F = 27.954 | 2, 14.924 | **<0.001** | 2 vs 3; 2 vs 4 | — |
| Work | TA MTU work | GLM | F = 3.362 | 2, 4.492 | 0.128 | None | — |
| Work | LG MTU work | GLM | F = 3.094 | 2, 11.3 | 0.085 | None | p = 0.009 |
| Work | TA fascicle work | GLM | F = 3.547 | 2, 4.054 | 0.129 | None | — |
| Work | LG fascicle work | GLM | F = 2.240 | 2, 10.23 | 0.156 | None | — |
| Work | TA tendon energy absorption | GLM | F = 2.683 | 2, 0.89 | 0.111 | None | p < 0.001 |
| Work | LG tendon energy absorption | GLM | F = 1.028 | 2, 9.181 | 0.395 | None | — |

**Supplementary Table S5.** Summary of paired t-tests.

| **Domain** | **Response variable** | **Test** | **Test statistic** | **df** | **P (two-sided)** |
|---|---|---|---|---|---|
| Power | TA/LG Peak MTU Power | Paired T-Test | 2CoM T= -3.102<br>3CoM T= -3.721<br>4CoM T= -2.299 | 2CoM: 17<br>3CoM: 19<br>4CoM: 18 | 2CoM: 0.006<br>3CoM: 0.001<br>4CoM: 0.034 |
| Power | TA/LG Peak Fascicle Power | Paired T-Test | 2CoM T= -3.033<br>3CoM T= -3.284<br>4CoM T= -2.179 | 2CoM: 9<br>3CoM: 9<br>4CoM: 9 | 2CoM: 0.014<br>3CoM: 0.006<br>4CoM: 0.057 |
| Work | TA/LG MTU Work | Paired T-Test | 2CoM T= -4.838<br>3CoM T= -4.892<br>4CoM T= -2.210 | 2CoM: 17<br>3CoM:19<br>4CoM: 18 | 2CoM: 0.006<br>3CoM < 0.001<br>4CoM: 0.040 |
| Work | TA/LG Fascicle Work | Paired T-Test | 2CoM T= -3.066<br>3CoM T= -3.602<br>4CoM T= -2.296 | 2CoM: 9<br>3CoM: 9<br>4CoM: 9 | 2CoM: 0.014<br>3CoM: 0.006<br>4CoM: 0.047 |

